# Post-fire landscapes reshape the mating behaviors of dragonflies

**DOI:** 10.64898/2026.12.06.771737

**Authors:** Sarah E. Nalley, Michael P. Moore

## Abstract

Wildfires are reshaping the American West, destroying vegetation and creating warmer, drier habitats. Although research details how animals grow and survive after wildfire, impacts on mating behavior remain poorly understood. Dragonflies offer an ideal model given their 1) energetically demanding territorial mating behaviors and 2) melanin wing ornaments, which improve mating success but increase overheating risk and energetic costs. We tested if burned habitats impede dragonfly territorial behaviors, particularly in males with ornaments. Behavioral observations showed that, compared to unburned habitats, all males had shorter territorial fights after wildfire. This effect was strongest in ornamented males, who also engaged in more interspecific fights in burned habitats. We next tested if habitat warming, limited food, or breeding habitat loss following wildfire could explain these changes. Field measurements confirmed that burned habitats were hotter and non-ornamented males were warmer at burned sites. Ornamented males, however, had similar body temperatures between habitat types but perched more frequently at burned sites. Neither body condition nor aquatic vegetation cover was lower in burned habitats, suggesting wildfire impeded dragonfly territorial behaviors primarily through habitat warming. Our findings indicate that behaviors underlying reproduction can reveal species’ sensitivities to wildfire that measures of survival or growth may overlook.

## INTRODUCTION

Wildfires leave a lasting environmental legacy on the landscape, removing vegetation, warming the local climate, and redistributing food resources [1–3]. Recent attention has focused on how animals adjust their behavior to grow and survive in burned habitats [4–6]. Even when adults can grow and survive after a wildfire, however, reproduction may still be disrupted. In particular, reproductive behaviors such as courtship, competition, and mate signaling are sensitive to environmental change [7–9]. Environmental changes like those that follow a wildfire have been shown to alter mating behavior in other contexts [10–13]. Despite this, it is largely unknown how wildfire alters the mating behaviors of animals.

Wildfire-driven environmental change might especially affect if or how adults compete for reproductive territories. Such interactions are already physiologically and cognitively demanding for many species [14,15], and post-fire conditions could exacerbate these challenges in multiple ways. For example, thermal stress can halt competitive behavior and force adults to prioritize maintaining physiological function over territorial defense [16–18]. In the aftermath of a wildfire, the warmer, more exposed conditions could therefore limit the ability of individuals to initiate or sustain defensive behavior. Breeding habitat availability also shapes territorial interactions [19–21]. The loss of vegetation following fire could compress suitable breeding habitat, increasing encounter rates and the likelihood of costly competition with heterospecifics that pose no reproductive threat. Sustaining competitive interactions further depends on energetic condition [14,22]. Limited food resources in post-fire landscapes may restrict the energy available to fuel lengthy territorial battles [23,24]. Thus, adults may struggle to sustain territorial competition in burned habitats where thermal stress is elevated, breeding territory is reduced, and nutrition is limited.

The effects of burned habitats on male competitive behavior may also depend on the traits that adults use to compete for territories and mates. Sexual traits could interact with post-fire conditions to influence competition because they can generate heat, depend on specific sensory conditions, and often reflect individual condition [25–27]. For example, many species use dark patches of pigmentation to intimidate rivals and court mates, but these ornaments can absorb solar radiation and cause overheating [28–30]. In hotter burned habitats, this added heat load may push males with dark ornaments closer to their physiological limits during territorial competition. Likewise, the effectiveness of signaling traits like ornaments can depend on the sensory conditions under which they are perceived [31,32]. Brighter, more homogeneous visual environments following wildfire could change the visibility of traits that males use to detect and assess rivals, potentially increasing the frequency of misdirected contests with non-threatening heterospecifics. Finally, the production and maintenance of sexual ornaments require substantial energetic investment [33–35]. These costs may leave ornamented adults especially vulnerable to reduced prey availability in post-fire habitats and limit their capacity to sustain territorial displays. Overall, in brighter and hotter burned habitats where energy and vegetation may be scarce, ornamented animals may struggle more to defend reproductive territories and secure mating opportunities.

Here, we used dragonflies to test the proposition that wildfires impede territorial mating behavior. Adult dragonflies are well suited for such a study because males compete intensely for mating territories at wetlands [36], and some species possess melanin-based wing ornaments that could increase sensitivity to post-fire conditions. We first hypothesized that wildfire impedes the territorial behaviors of male dragonflies, particularly those with ornaments. We observed dragonfly behaviors in the field to test if adults in burned habitats are less likely to fight, engage in shorter contests, and are more likely to fight heterospecifics. We also tested if any constraints are more pronounced in males of species with melanin wing ornaments. To evaluate whether thermal stress, reduced breeding habitat, or prey limitation could be major problems for dragonflies after a fire, we integrated thermal and physiological measurements of territorial males with habitat measurements from the field and satellite imagery. If thermal stress in post-fire habitats constrains territorial performance, we would expect microhabitat temperatures to be higher and males to either have higher body temperatures or engage in more thermoregulatory behavior. If reduced breeding habitat after fire hinders territorial behavior, we would expect less aquatic vegetation cover at ponds in burned habitats. If reduced prey availability in post-fire habitats limits territorial behavior, we would expect dragonflies to be in poorer body condition at burned sites than at unburned sites.

## METHODS

### Overview

We investigated if and how wildfire-driven habitat changes inhibit male dragonfly mating behaviors. We first quantified territorial behavior in burned and unburned habitats, including ornament-dependent effects on the probability of territorial fights, interspecific aggression, and the duration of fights. We then tested whether wildfire-driven changes in temperature, thermoregulatory behavior, availability of defensible mating habitat, or body condition could plausibly limit mating behavior in burned landscapes.

### Study system

Dragonflies exhibit conspicuous mating behaviors and traits in the wild. While females occupy less demanding environments and return to the water primarily to mate, adult males spend almost all of their active hours fiercely defending territories concentrated along the margins of ponds and lakes where mating and egg-laying occur [36,37]. Many species also exhibit melanin-based wing ornaments (table S1), which function as visual signals during male-male competition and courtship [34,36] and may increase sensitivity to post-fire conditions during territorial defense.

### Research sites

We conducted fieldwork in 2023 and 2024 at ponds and lakes in the Southern Rocky Mountains of Colorado and Wyoming, including five unburned sites and six sites within the perimeters of three wildfires: the Calwood Fire (2020; 4,093 ha burned), Cameron Peak Fire (2020; 84,544 ha), and Mullen Fire (2020; 71,580 ha) (figure 1). Since this region has experienced many recent fires, we considered sites across wildfires that burned in 2020. We identified burned sites within wildfire perimeters defined by Monitoring Trends in Burn Severity [38] and chose nearby unburned sites. We selected sites based on field safety and accessibility, including proximity to a road or trail, and excluded sites where high winds prevented reliable behavioral observations. The median distance between sites of opposite burn status in the same wildfire area was 6.03 km (IQR=11.33 km; range=0.39 to 25.61 km).

**Figure 1.**
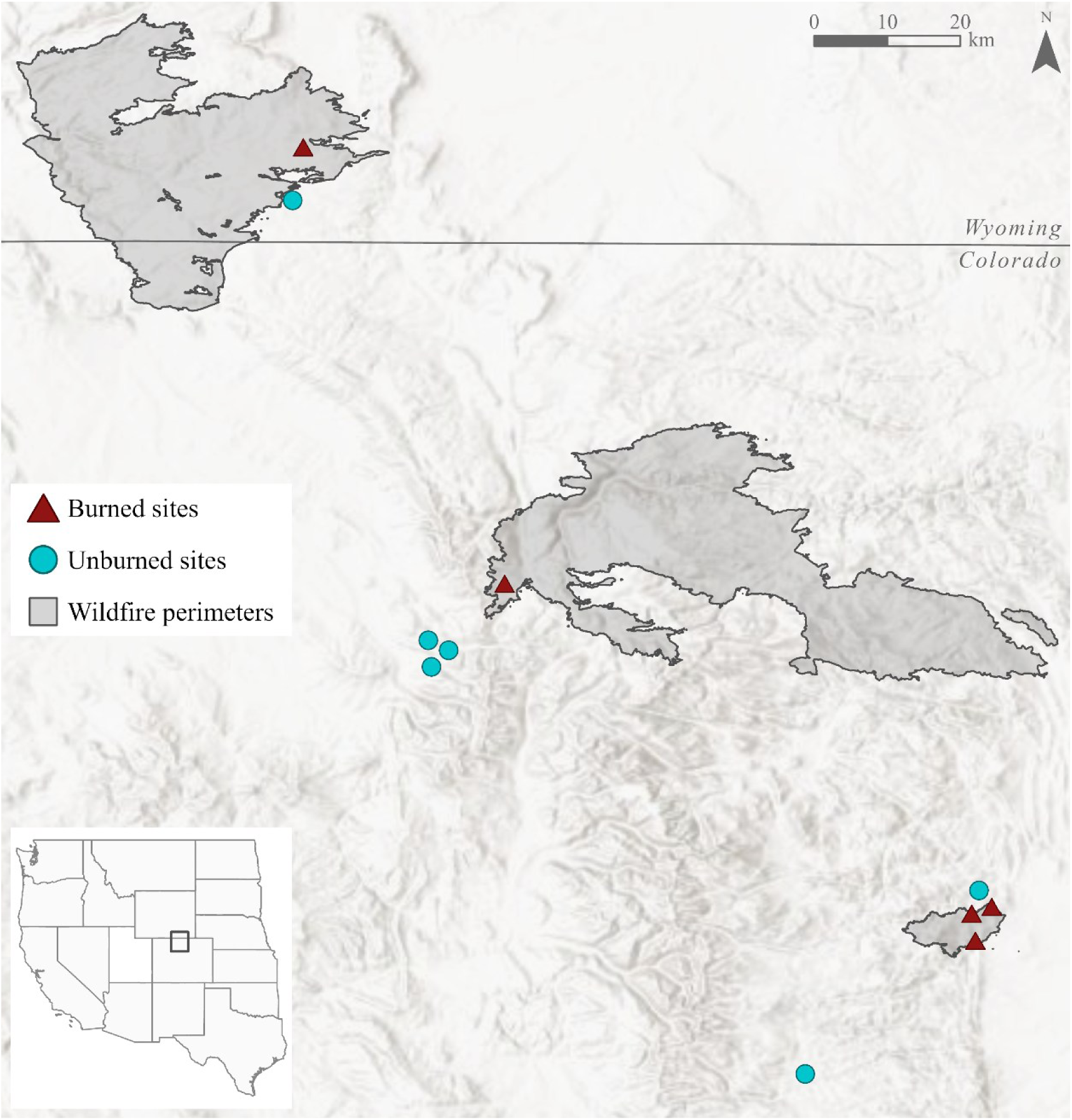
Research sites and wildfire perimeters for the Mullen Fire (point of origin: 41.15304°N, 106.46740°W), Cameron Peak Fire (40.47683°N, 105.82250°W), and Calwood Fire (40.14610°N, 105.39160°W) [105]. Inset shows the extent of the study area (black rectangle) within the western United States.

Each day, we selected a site to visit according to the number of prior visits and the forecast. To ensure field safety and avoid traveling to sites when dragonflies are unlikely to be active, we did not visit a site when forecasts predicted a high chance of rain, cloud cover, or temperatures below 20 °C for most of the day, or when there was any risk of flash flooding at burned sites [39]. We conducted research from 10:00 to 16:00 MDT when weather conditions permitted [34,40].

### Do wildfires impede dragonfly territorial behavior?

#### Field methods

We observed dragonfly behaviors during the summer of 2023. At each site, we established at least four fixed observation locations around the perimeter of the pond near the cardinal edges (north, south, east, west) to maximize the distance between observation locations where access and visibility allowed. We added one to two additional observation locations for ponds larger than 500 m^2^ to improve sampling coverage [41–43]. Before arriving at a site, we flipped a coin twice to randomize the starting location (e.g., first flip for north–south vs east–west; second flip for north vs south if the first flip landed on north–south).

At the starting location, we conducted a 10-minute survey, recording the time of day, dragonfly species, behaviors, and the duration of territorial fights [34]. We used an ethogram to classify dragonfly behaviors (figure S1). For each territorial fight, we recorded both participants to species and used a stopwatch to measure the duration (seconds) from competitor recognition to disengagement [44–46]. We classified fights between individuals of different species as interspecific interactions. After each 10-minute observation, we moved clockwise to the next observation location and continued until 16:00 MDT or as long as weather conditions permitted. We conducted a median ± SD of 4.20 ± 1.39 hours of observation per day (range=1.83 to 6.67 hours) over 21 observation days across 11 sites. One researcher (SEN) conducted all observations.

To compare patterns of male competitive behavior between burned and unburned habitats, we restricted analyses to the 19 species we observed fighting and fit linear and generalized linear mixed-effects models using the lme4 package [47] in R version 4.5.0 [48]. For binomial models using a logit link and models of ln-transformed fight duration, we report exponentiated estimates as ratios. All models included random intercepts for wildfire ID to account for non-independence among sites sharing similar environmental conditions (e.g., climate, elevation); date to account for daily variability; observation location at a site on a given date to account for potential non-independence within spatiotemporal sampling units; and genus and species to account for non-independence associated with shared evolutionary history.

We used an information-theoretic approach to compare candidate models corresponding to our three competing *a priori* hypotheses using AICc and the AICcmodavg package [49]. First, if wildfire does not alter male territorial behavior, an intercept-only model should receive the most support. Second, if wildfire impedes territorial behavior regardless of ornamentation, the best-supported model should include habitat type (burned vs unburned) as the only fixed effect. Finally, if burned habitats disproportionately constrain competitive behavior in ornamented males, the model with the greatest support should include habitat type, ornamentation (present vs absent), and their interaction as fixed effects. We ranked our three candidate models using AICc weights and evidence ratios. We evaluated hypotheses based on both the relative support of the corresponding model and whether the direction and magnitude of the estimated contrasts were consistent with our predictions.

To test if male dragonflies were less likely to fight in burned habitats, we compared the proportion of observed behaviors that were fights between habitat types. Relative to other behaviors that males exhibit while defending mating territory (i.e., patrol flights and perching), fighting is the most energetically costly and direct form of male-male competitive behavior and often determines territorial control [36,44]. We coded each behavior we observed during territory defense as either a fight (1) or a non-fighting behavior (0; patrol flights or perching). We then fit a binomial generalized linear mixed-effects model with a logit link, using a two-column matrix of fight and non-fighting behavior counts for each species during each 10-minute observation session as the response variable (n=769) [45,46].

To assess if territorial fights were more likely to involve heterospecifics at burned sites, we coded each fight as interspecific (1) or intraspecific (0). As above, we fit a binomial generalized linear mixed-effects model to the numbers of interspecific and intraspecific fights we observed for each species during each 10-minute observation (n=404).

To evaluate if territorial fights were shorter in burned habitats, we used a linear mixed-effects model with the mean duration of territorial fights as the response variable. Because individuals were not marked, we calculated the mean fight duration for each species during each 10-minute observation session (n=402) as a conservative approach [50–52]. We ln-transformed the response variable to improve residual normality and weighted the model by the number of fights per sampling unit to account for differences in the precision of mean fight durations [53–55]. To assess the robustness of our inference, we fit the model without weights (table S2) and separately modeled individual fight durations (n=1349; see supplementary material, table S3). Model rankings and parameter estimates were consistent across all three analyses.

### Which environmental changes might constrain dragonfly mating behavior after a wildfire?

#### Are dragonflies hotter in burned sites?

To evaluate if burned habitats could plausibly impose thermal constraints on territorial activity, we first tested if the structures that dragonflies use to defend territories were hotter in burned habitats than in unburned habitats. In summer 2024, we deployed four to six HOBO^®^ pendant temperature loggers around the pond margin on structures that dragonflies use for mating territories. We placed loggers at the beginning of each site visit (10:00) and collected them at the end (16:00, or as long as weather conditions permitted). We averaged microhabitat temperatures across all loggers at each site on each day to reduce temporal autocorrelation (figure S2) [56]. We used linear mixed-effects models with daily mean microhabitat temperature as the response variable (n=31). Using the same criteria described for the behavioral models, we compared support for two candidate models representing *a priori* hypotheses for microhabitat temperature: an intercept-only model corresponded to the hypothesis that burned microhabitats are not hotter than unburned microhabitats, and a model with habitat type (burned vs unburned) as a fixed effect represented the hypothesis that burned microhabitats are hotter than those in unburned. Both models included a random intercept for wildfire ID to account for non-independence among sites within the same wildfire area.

To test if the dragonflies themselves were hotter in burned sites than in unburned sites, we also measured thoracic surface temperatures of territorial males using a FLIR^®^ E54 thermal camera during behavioral observations in 2023. Surface temperatures closely track internal temperatures in odonates [57,58]. We used FLIR^®^ Thermal Studio software v. 2.0.40 to measure thoracic surface temperatures across the longitudinal body axis of each dragonfly. We used the maximum temperature as our primary metric because we could measure it consistently and precisely from the thermal images [59–61]. We averaged temperature measurements for individuals we knew we had photographed more than once (n=23). In total, we analyzed body temperatures for 60 individuals from 14 species across 7 genera, 10 sites, and 10 days. We modeled maximum thoracic temperature using linear mixed-effects models. We compared the same three candidate models using the information-theoretic approach described for the behavioral analyses. All models included random intercepts for wildfire ID, date, observation location (to account for thermal variability among microhabitats), and genus and species (to account for non-independence among taxa with shared thermal physiology and thermoregulatory traits). To evaluate whether inference was robust to the temperature metric used, we repeated the analysis using the mean thoracic temperature and obtained qualitatively comparable results (table S4).

To test if dragonflies were more likely to thermoregulate during territorial defense, we scored each observed behavior as either perching (1) or non-perching (0; fighting and patrol flights). Perching allows dragonflies to regulate solar exposure through changes in posture and reduce the energetic and thermal costs of activity [62,63]. We fit a binomial generalized linear mixed-effects model with the numbers of perching and non-perching observations for each species during each 10-minute observation session as the response variable (n=769). We included the same random intercepts and compared the same three candidate models as in the behavioral analyses.

#### Is there less defensible mating habitat in burned sites?

Adult dragonflies typically defend reproductive territories in vegetated areas within and around ponds. To assess if wildfire reduced the availability of potential territories, we used 30 cm multispectral imagery from the National Agriculture Imagery Program (NAIP) and the normalized difference water index (NDWI) to distinguish aquatic vegetation from open water or bare ground [64,65]. We validated pond boundaries and NDWI classifications against field observations and high-resolution imagery (see supplementary material; figure S3). As an index of available mating habitat, we modeled the proportion of each pond covered by vegetation (n=11) using beta regression with a logit link in the glmmTMB package [66]. To report vegetation cover as percentages, we back-transformed parameter estimates and multiplied them by 100. As in the microhabitat temperature analysis, we evaluated two competing *a priori* hypotheses: an intercept-only model corresponding to the hypothesis that ponds in burned habitats do not have less vegetation cover where dragonflies can defend territories, and a model with habitat type as the predictor representing the hypothesis that burned ponds have less vegetation cover than unburned ponds.

#### Do dragonflies have less energetic stores in burned sites?

To evaluate potential nutritional constraints on territorial mating behavior in burned habitats, we tested whether dragonflies were in poorer body condition than those in unburned habitats. Body condition serves as a proxy for nutritional state, with lower mass than expected for a given body length indicating poorer condition [67,68]. Previous work has linked this measure of body condition to adult ornament development in odonates [69]. In 2024, we measured the body length and mass of territorial adult males in burned and unburned habitats. We captured dragonflies using an aerial insect net, placed them in individual Ziploc^®^ bags, and stored them in a soft-sided cooler on ice for <90 min [34,70]. After cooling, we measured each dragonfly’s body mass (mg) using a portable scale (OHAUS^®^ Precision Scout), photographed it in a standardized lightbox, and used ImageJ [71] to measure body length from the top of the head to the cerci tips. We quantified body condition as residuals from species-specific linear models of ln-transformed body mass (mg) on body length (mm). We analyzed these residuals using linear models, restricting analyses to species with ≥5 measurements per habitat type [67,72,73]. For each of three species (*Leucorrhinia proxima*, n=23; *Libellula quadrimaculata*, n=48; and *Sympetrum internum*, n=118), we compared support for competing *a priori* hypotheses about body condition: an intercept-only model represented the hypothesis that body condition does not differ between burned and unburned sites, and a model with habitat type as the predictor corresponded to the hypothesis that territorial males at burned sites are in poorer condition than those at unburned sites.

## RESULTS

### Do wildfires impede dragonfly territorial behavior?

We found little evidence that the probability of observing territorial fights relative to other territorial behaviors differed between burned and unburned habitats or depended on an interaction between habitat type and wing ornamentation. The intercept-only model received 2.14x and 15.69x more support (AICc weight [*w_i_*]=0.65) than the habitat-type-only model and the model including the interaction between habitat type and wing ornamentation, respectively (figure 2a, table S5).

**Figure 2.**
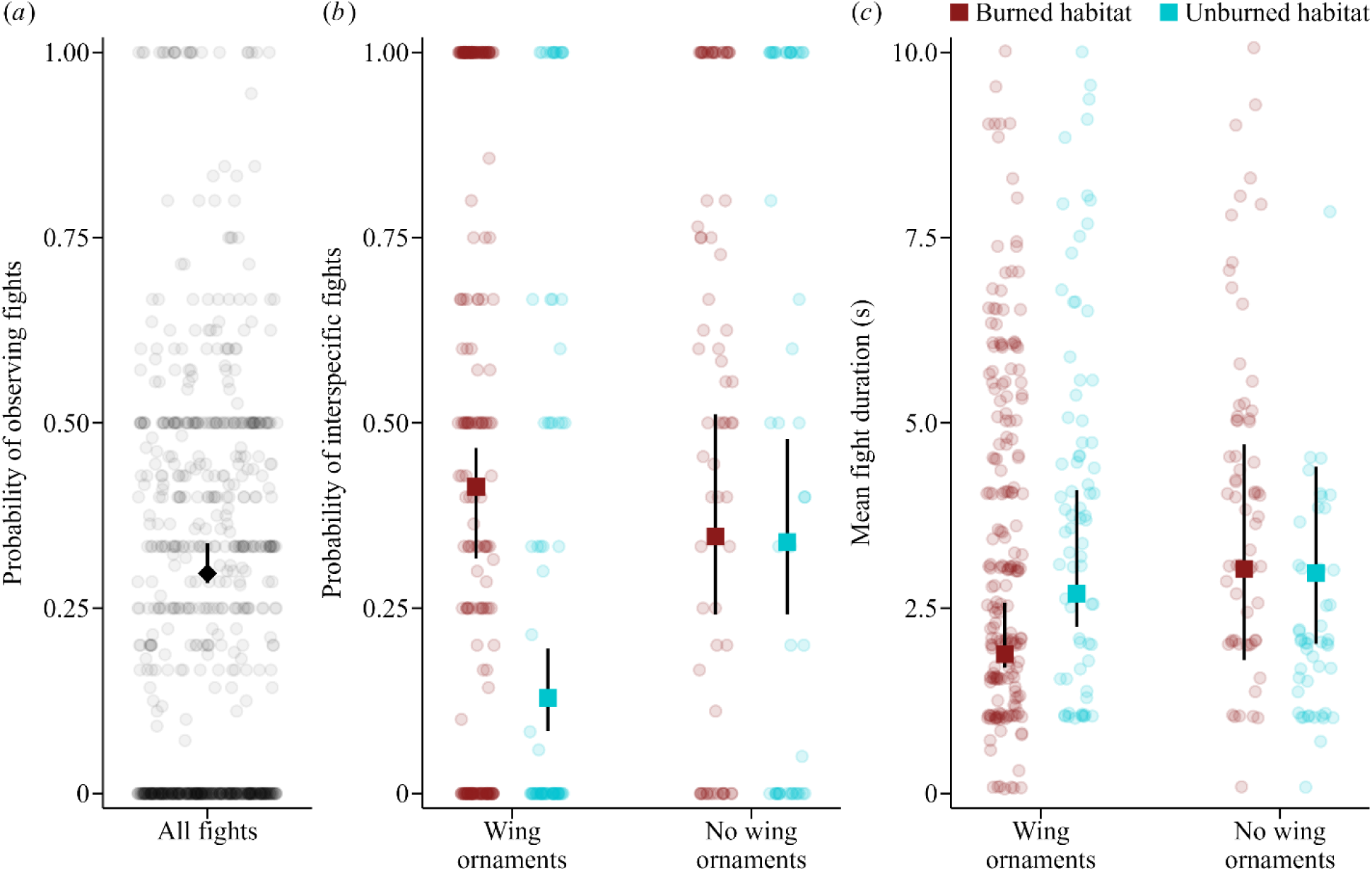
(a) The overall probability of observing territorial fights, (b) the probability of interspecific fighting, and (c) the mean duration of territorial fights in burned and unburned habitats. The diamond in (a) shows the overall estimated probability, and the squares in (b–c) show estimated marginal means. Error bars are 95% confidence intervals from 500 bootstrap replicates. Points show the underlying data per sampling unit: (a) the proportion of observed behaviors that were fights, (b) the proportion of fights that were interspecific, and (c) mean fight durations. For visualization, observations exceeding 10 seconds are not shown in (c) but were retained in the analysis.

In contrast, the identity of rivals involved in territorial fights differed between habitat types for males from ornamented species. These males had nearly five times the odds of fighting heterospecifics in burned habitats as in unburned habitats (odds ratio [OR] ± standard error=4.77±2.62, 95% CI: 1.62 to 14.00), while non-ornamented males showed comparable odds of interspecific fights between habitat types (OR=1.03±0.77, 95% CI: 0.24 to 4.42; figure 2b). The best-supported model included the interaction between habitat type and wing ornamentation (*w_i_=*0.84), with 7.39x and 19.71x more support than the habitat-type-only and intercept-only models, respectively (table S6).

Territorial fights were shorter in burned habitats, with some evidence that this effect was stronger among males from ornamented species. The best-supported model of fight duration included the interaction between habitat type and wing ornamentation (*w_i_*=0.59), which received 1.69x more support than the habitat-type-only model and 9.77x more support than the intercept-only model (table S7). The habitat-type-only model indicated that fights were 29% shorter in burned habitats than in unburned habitats (burned/unburned duration ratio=0.71±0.11, 95% CI: 0.52 to 0.96). The interaction model indicated a stronger effect of habitat type on ornamented males, whose fights were 30% shorter in burned habitats than in unburned habitats (duration ratio=0.70±0.10, 95% CI: 0.53 to 0.92), whereas fight duration did not clearly differ between habitat types for non-ornamented males (duration ratio=1.02±0.22, 95% CI: 0.66 to 1.57; figure 2c). The elevated interspecific fighting in burned habitats did not appear to fully explain this pattern: when we analyzed contest types separately for ornamented males, we found only weak evidence of shorter fights in burned habitats for both interspecific fights (n=266; duration ratio=0.73±0.24, 95% CI: 0.37 to 1.44) and intraspecific fights (n=283; duration ratio=0.81±0.11, 95% CI: 0.62 to 1.08).

### Which environmental changes might constrain dragonfly mating behavior after a wildfire?

#### Are dragonflies hotter in burned sites?

Territorial structures within dragonfly mating microhabitat were 8.48±2.17°C hotter at burned sites than at unburned sites (95% CI: 4.05 to 12.92°C; figure 3a). The habitat-type-only model of microhabitat temperature received 265.85x more support (*w_i_=*1.00) than the intercept-only model (table S8).

**Figure 3.**
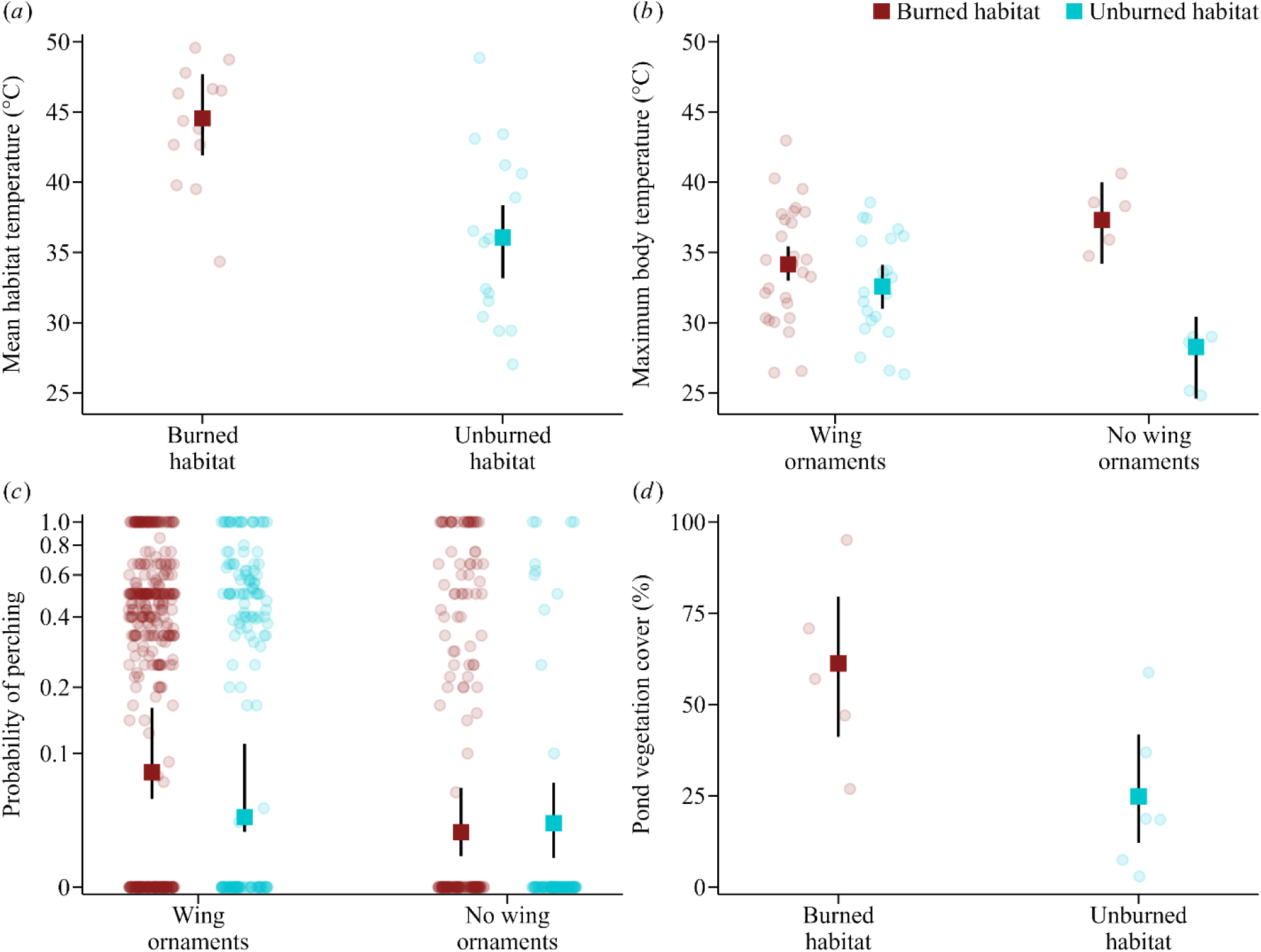
(a) Daily microhabitat temperatures, (b) dragonfly body temperatures, (c) the probability of observing perching behavior, and (d) the percent of pond area covered by aquatic vegetation in burned and unburned habitats. Squares show estimated marginal means with 95% confidence intervals from 500 bootstrap replicates. Points show (a) daily mean temperatures per site, (b) the average maximum body temperature per individual, (c) the proportion of behaviors classified as perching within each sampling unit, and (d) percent vegetation cover per site. The y-axis in (c) is displayed on a pseudo-logarithmic scale.

Males from non-ornamented species were also hotter in burned habitats than in unburned habitats by 9.04±2.92°C (95% CI: 2.91 to 15.18°C). Despite the warmer microhabitats, males from ornamented species exhibited relatively similar body temperatures in burned and unburned habitats (*β*=1.58±2.02°C, 95% CI: −3.52 to 6.68°C; figure 3b), although their body temperatures were 4.31±2.40°C higher than those of males from non-ornamented species in unburned sites (95% CI: −1.36 to 9.98°C). The model including the interaction between habitat type and wing ornamentation (*w_i_=*0.65) received 3.63x and 3.73x more support than the habitat-type-only and intercept-only models, respectively (table S9).

Thermoregulatory perching behavior also differed between males from ornamented and non-ornamented species across habitat types. Ornamented males had higher odds of perching while defending mating territory in burned habitats than in unburned habitats (OR=1.93±0.87, 95% CI: 0.79 to 4.67), while males from non-ornamented species showed no such increase (OR=0.84±0.49, 95% CI: 0.27 to 2.63; figure 3c). The best-supported model included the interaction between habitat type and wing ornamentation (*w_i_=*0.81), receiving 8.09x more support than the intercept-only model and 9.21x more than the habitat-type-only model (table S10).

#### Is there less defensible mating habitat in burned sites?

Contrary to our prediction, aquatic vegetation cover was greater at burned sites than at unburned sites, with an estimated absolute difference of 36.42±12.42% (95% CI: 12.09 to 60.76%; figure 3d). The habitat-type-only model received 2.53x more support (*w_i_*=0.72) than the intercept-only model (table S11).

#### Do dragonflies have less energetic stores in burned sites?

We found no evidence that the body condition of territorial males was lower in burned habitats than in unburned habitats for any of the three most abundant species: *L. proxima* (*β*=-0.05±0.04, 95% CI: −0.13 to 0.02; figure S4a), *L. quadrimaculata* (*β*=0.10±0.07, 95% CI: −0.05 to 0.25; figure S4b), or *S. internum* (*β*=0.00±0.03, 95% CI: −0.05 to 0.05; figure S4c). The intercept-only models received 1.35x, 1.13x, and 2.87x more support than the habitat-type-only models for *L. proxima*, *L. quadrimaculata*, and *S. internum*, respectively (table S12).

## DISCUSSION

Animals that cannot simply relocate after a wildfire must cope with the conditions in burned habitats or adjust their behavior. Research has extensively documented how animals survive in post-fire environments [74–76], but growing evidence suggests that reproductive processes can be more vulnerable to environmental stress [9,77,78]. Despite this, little is known about whether animals can sustain the complex and demanding behaviors that support mating after wildfire. Here, we found that male dragonflies altered their territorial behavior in burned habitats, with the strongest responses occurring in males from species with melanin wing ornaments. All males continued defending breeding territories in burned habitats, but contests were shorter overall. Furthermore, males from ornamented species disproportionately reduced the duration of their contests, devoted more time to thermoregulatory behavior, and increased interspecific fighting. These findings suggest that post-fire habitats impede territorial competition and that melanin wing ornaments increase sensitivity to these conditions.

In species that defend spatially explicit reproductive territories, like dragonflies, changes in territorial behaviors can have outsized effects on the reproductive dynamics of the population. For example, our results indicate that males in burned sites struggle to sustain contests with conspecific rivals while engaging more often with heterospecifics. As a result, territories in burned habitats may offer fewer mating benefits relative to the effort required to defend them, making these habitats less worthwhile for reproduction in the first place. Among the males that choose to breed at these sites, changes in competitive behavior like those we observed could also alter how mating opportunities are distributed [79,80]. Such changes could shift sexual selection toward males better able to sustain territorial defense in burned habitats and alter the pool of mates available to females [7,81]. Thus, our findings suggest that wildfire could ultimately shape whether animals breed at a given site and which individuals are most successful when they do.

Several lines of evidence are consistent with thermal stress as the most plausible mechanism underlying the changes we observed to territorial behavior in burned habitats. Structures that dragonflies use to defend territories were approximately 8°C hotter in burned habitats than those in unburned habitats. Males from ornamented species also had nearly twice the odds of thermoregulating in burned habitats as in unburned habitats while maintaining similar body temperatures between habitat types, whereas males from non-ornamented species did not adjust their thermoregulatory behavior and exhibited higher body temperatures in burned habitats. By contrast, we found no evidence that breeding habitat was limited, as burned ponds had greater aquatic vegetation cover than unburned ponds. Nutritional stress seems similarly implausible, as the body condition of adult males did not differ between habitat types. Although our data do not directly establish that warmer conditions caused the behavioral shifts, the hotter microhabitats, altered thermoregulatory behavior, and higher body temperatures collectively support post-fire habitat warming as a likely driver of changes in competitive behavior.

The disproportionate response of ornamented males to burned habitats supported our hypothesis that melanin wing ornaments would increase sensitivity to post-fire warming. This pattern aligns with evidence across taxa that dark pigmentation can impose greater thermal costs under warmer conditions [28,30,82]. Recent research on lizards also found that individuals tended to exhibit lighter dorsal coloration in burned habitats, consistent with greater thermal costs of darker phenotypes after fire [83]. Such costs may be particularly consequential during territorial contests, when males must sustain competitive behavior in the exposed and hotter environments created by fire. Under these conditions, ornamented males may reach physiological limits sooner by depleting short-term energetic reserves more rapidly or overheating more readily [14,84]. How species respond to these physiological challenges may depend on their tolerance of post-fire conditions. Recent evidence shows that ornamented dragonflies are no longer being observed in places with the greatest increase in temperatures and the most area burned by wildfire, suggesting that more sensitive taxa may have declined or disappeared from burned sites [85,86]. Since our observations reflect the responses of species that are resilient enough to continue breeding in burned habitats at all, our findings likely underestimate the total consequences of wildfire for dragonflies.

Males from ornamented species fought heterospecifics more often in burned habitats, indicating that wildfire altered the identity of rivals involved in territorial contests. Ornament-dependent increases in heterospecific fighting could arise if post-fire conditions change encounter rates or impair discrimination between species. While higher temperatures can elevate activity in ectotherms [87], post-fire conditions did not influence the overall probability of fighting or interspecific fighting in males from non-ornamented species. However, if fewer structures remain thermally suitable in burned habitats, males may concentrate in fewer territories, increasing encounter rates and interspecific fighting [88,89]. The substantially warmer territorial structures we observed in burned sites are consistent with this possibility. Changes in assemblage composition could also contribute to the observed pattern if, for example, thermally sensitive species become less common at burned ponds, making encounters with heterospecifics more likely than those with conspecifics [86,90,91]. Alternatively, wildfire-driven disruptions to the signaling environment could explain this result. Vegetation loss after wildfire simplifies visual backgrounds and increases ambient light. Because wing ornaments function as color-based sexual signals involved in species recognition and rival assessment [92,93], changes in background complexity and lighting can alter how signals are perceived [94,95]. Determining the underlying mechanism will require linking encounter rates to thermal microhabitat availability, assemblage composition, and visual conditions after wildfire.

Environmental disturbance can alter the relative mating benefits and ecological costs of mating-related traits, making wildfire-driven changes in selection a plausible consequence of altered territorial behavior [7,96]. The stronger behavioral responses of males from ornamented species suggest that wildfire may alter the competitive advantage associated with wing ornamentation [34,97]. Selection on male ornamentation could therefore differ between burned and unburned habitats if altered territorial behavior changes which males gain access to breeding territories and mates [81,98]. Changes in territorial behavior and the advantages associated with wing ornaments would not necessarily affect demography, as females may mate with alternative males [16,99,100]. Population-level consequences would be more likely if these changes reduce female breeding success, the number or quality of offspring, or recruitment [101,102]. Evaluating these possibilities will require linking territorial behavior to individual mating success and reproductive output in burned and unburned habitats.

## Conclusion

Wildfires are increasing in size, frequency, and intensity in many regions of the world [103]. Animal responses to wildfire are often evaluated through survival and growth, yet environmental stress can compromise reproduction without causing mortality [9,77]. Our work shows that wildfire reshaped habitats in ways that altered male reproductive behaviors, with the strongest effects observed in species bearing sexual ornaments. The many taxa whose mating involves specialized behaviors and traits may therefore be especially vulnerable to post-fire environments. As fire activity intensifies worldwide, understanding how animals both survive and reproduce in burned habitats is critical for forecasting the health of populations [104]. Our study indicates that reproductive behavior can reveal animal responses to wildfire that may not be evident from measures of survival or growth alone.

## Acknowledgements

Funding was provided by the University of Colorado Denver and research permissions by Boulder County Parks & Open Space, Arapaho and Roosevelt National Forests, and Medicine Bow-Routt National Forests. We thank Arapaho and Roosevelt National Forests staff for fieldwork assistance; K. Kelsey, G. Ragland, A. Vajda, and M. Wunder for guidance; and N. Leith and the Moore Lab group for feedback that improved the manuscript.

## Author contributions

Both authors conceived and designed the study and revised the manuscript. SEN collected and analyzed the data and drafted the manuscript. MPM secured funding and supervised the research.

## Ethics

Ethical approval was not required. The US Forest Service determined that special use authorization was not required under 36 CFR § 251.50(e)(1). Boulder County Parks & Open Space granted research permits nos. 23-11290 and 24-11345.

## Data accessibility

All data and code are available via Zenodo at https://doi.org/10.5281/zenodo.24760058.

