## Supplementary material (texts S1-S2, tables S1-S12, and figures S1-S4) for "Post-fire landscapes reshape the mating behaviors of dragonflies"

##### Text S1. All fight durations

We did not mark individual dragonflies, making it possible that we recorded multiple fights from the same individual within a day. To assess the sensitivity of our results to averaging fight durations, we fit an additional linear mixed-effects model retaining all recorded fight durations as distinct observations ($n=1349$). We ln-transformed the response variable to improve normality of the residuals. Parameter estimates and model rankings were similar across the three analyses, indicating that our inference was robust to how we aggregated and weighted fight durations.

##### Text S2. Defensible mating habitat

To create an index of defensible mating territory for male dragonflies in burned and unburned habitats, we estimated the proportion of vegetation cover within the pond perimeter at each site. We mapped an approximate boundary around the pond between saturated and dry soil in the field using GAIA GPS, then verified that these perimeters aligned with NAIP natural and color infrared imagery. Next, we calculated the NDWI spectral index using the green and near-infrared spectral bands from the NAIP color infrared imagery [64] and applied one of three modified threshold values to ensure that vegetation cover and open water were consistently masked [65]. For two sites with only NAIP imagery from 2022, we compared the NDWI overlays with 15-cm resolution Google Earth imagery from summer 2023 to confirm consistent masking across sites. We visually checked all NDWI overlays against our 2023 field photos, then calculated the proportion of the estimated pond area covered by vegetation. We analyzed geospatial data in ArcGIS Pro v.3.4.3 using the Albers Equal Area Conic projection (ESRI:102003).

### SUPPLEMENTARY TABLES

**Table S1.** Dragonfly species included in the models of territorial behaviors (n=19) and body temperature (n=14), with their wing ornamentation. Asterisks indicate species we included in the body temperature analysis.

| Species name | Wing ornaments |
| --- | --- |
| *Aeshna eremita* | No |
| *Aeshna interrupta** | No |
| *Aeshna palmata** | No |
| *Anax junius* | No |
| *Cordulia shurtleffii* | No |
| *Erythemis simplicicollis** | No |
| *Leucorrhinia borealis** | Yes |
| *Leucorrhinia intacta** | Yes |
| *Leucorrhinia proxima** | Yes |
| *Libellula forensis** | Yes |
| *Libellula luctuosa* | Yes |
| *Libellula pulchella** | Yes |
| *Libellula quadrimaculata** | Yes |
| *Plathemis lydia** | Yes |
| *Rhionaeschna multicolor* | No |
| *Somatochlora hudsonica** | Yes |
| *Somatochlora semicircularis** | Yes |
| *Sympetrum corruptum** | No |
| *Sympetrum internum** | Yes |

**Table S2.** Model comparison results and parameter estimates from unweighted linear mixed-effects models of the ln-transformed mean duration of territorial fights. We fit models using maximum likelihood for model comparison and refit them using restricted maximum likelihood to obtain parameter estimates. Estimates ± standard error and 95% confidence intervals are presented on the response scale. K: number of parameters; ΔAICc: difference in AICc from the top model; $w_i$: Akaike weight; evidence: ratio of the Akaike weight of the best-supported model to that of the focal model.

| Fixed effects | K | ΔAICc | $w_i$ | Evidence | Parameter | Wing ornaments | Estimate ± SE | 95% CI |
|---|---|---|---|---|---|---|---|---|
| Wing ornaments x habitat type interaction | 10 | 0.00 | 0.72 | 1.00 | Burned/unburned duration ratio | No | 1.21 ± 0.28 | 0.76 to 1.93 |
| | | | | | | Yes | 0.69 ± 0.12 | 0.48 to 0.98 |
| Habitat type | 8 | 2.99 | 0.16 | 4.46 | Burned/unburned duration ratio | NA | 0.75 ± 0.14 | 0.51 to 1.10 |
| Intercept | 7 | 3.56 | 0.12 | 5.94 | Geometric mean | NA | 2.23 ± 0.86 | 0.52 to 9.56 |

**Table S3.** Model comparison results and parameter estimates from linear mixed-effects models of the ln-transformed duration of all observed territorial fights. We fit models using maximum likelihood for model comparison and refit them using restricted maximum likelihood to obtain parameter estimates. Estimates ± standard error and 95% confidence intervals are presented on the response scale. K: number of parameters; ΔAICc: difference in AICc from the top model; $w_i$: Akaike weight; evidence: ratio of the Akaike weight of the best-supported model to that of the focal model.

| Fixed effects | K | ΔAICc | $w_i$ | Evidence | Parameter | Wing ornaments | Estimate ± SE | 95% CI |
|---|---|---|---|---|---|---|---|---|
| Wing ornaments x habitat type interaction | 10 | 0.00 | 0.75 | 1.00 | Burned/unburned duration ratio | No | 1.03 ± 0.22 | 0.68 to 1.56 |
| | | | | | | Yes | 0.68 ± 0.10 | 0.50 to 0.91 |
| Habitat type | 8 | 2.47 | 0.22 | 3.43 | Burned/unburned duration ratio | NA | 0.69 ± 0.10 | 0.50 to 0.94 |
| Intercept | 7 | 6.55 | 0.03 | 26.41 | Geometric mean | NA | 2.14 ± 0.71 | 0.61 to 7.57 |

**Table S4.** Model comparison results and parameter estimates for linear mixed-effects models of mean body temperature (°C). We fit models using maximum likelihood for model comparison and refit them using restricted maximum likelihood to obtain parameter estimates. K: number of parameters; ΔAICc: difference in AICc from the top model; $w_i$: Akaike weight; evidence: ratio of the Akaike weight of the best-supported model to that of the focal model.

| Fixed effects | K | ΔAICc | $w_i$ | Evidence | Parameter | Wing ornaments | Estimate ± SE | 95% CI |
|---|---|---|---|---|---|---|---|---|
| Wing ornaments x habitat type interaction | 10 | 0.00 | 0.46 | 1.00 | Burned–unburned difference | No | 8.61 ± 3.04 | 2.22 to 15.00 |
| | | | | | | Yes | 1.68 ± 2.12 | -3.74 to 7.10 |
| Habitat type | 8 | 0.92 | 0.29 | 1.58 | Burned–unburned difference | NA | 2.88 ± 1.91 | -1.46 to 7.23 |
| Intercept | 7 | 1.29 | 0.24 | 1.90 | Mean | NA | 32.36 ± 1.33 | 26.22 to 38.50 |

**Table S5.** Model comparison results and parameter estimates from generalized linear mixed-effects models of the probability of observing territorial fights. Parameter estimates ± standard error and 95% confidence intervals are presented on the response scale. K: number of parameters; ΔAICc: difference in AICc from the top model; $w_i$: Akaike weight; evidence: ratio of the Akaike weight of the best-supported model to that of the focal model.

| Fixed effects | K | ΔAICc | $w_i$ | Evidence | Parameter | Wing ornaments | Estimate ± SE | 95% CI |
|---|---|---|---|---|---|---|---|---|
| Intercept | 6 | 0.00 | 0.65 | 1.00 | Probability | NA | 0.30 ± 0.04 | 0.22 to 0.39 |
| Habitat type | 7 | 1.52 | 0.30 | 2.14 | Burned/unburned odds ratio | NA | 1.26 ± 0.40 | 0.67 to 2.36 |
| Wing ornaments x habitat type interaction | 9 | 5.51 | 0.04 | 15.69 | Burned/unburned odds ratio | No | 1.21 ± 0.52 | 0.52 to 2.83 |
| | | | | | | Yes | 1.26 ± 0.41 | 0.67 to 2.37 |

**Table S6.** Model comparison results and parameter estimates from generalized linear mixed-effects models of the probability of observing interspecific fights. Parameter estimates ± standard error and 95% confidence intervals are presented on the response scale. K: number of parameters; ΔAICc: difference in AICc from the top model; $w_i$: Akaike weight; evidence: ratio of the Akaike weight of the best-supported model to that of the focal model.

| Fixed effects | K | ΔAICc | $w_i$ | Evidence | Parameter | Wing ornaments | Estimate ± SE | 95% CI |
| --- | --- | --- | --- | --- | --- | --- | --- | --- |
| Wing ornaments x habitat type interaction | 9 | 0.00 | 0.84 | 1.00 | Burned/unburned odds ratio | No | 1.03 ± 0.77 | 0.24 to 4.42 |
| | | | | | | Yes | 4.77 ± 2.62 | 1.62 to 14.00 |
| Habitat type | 7 | 4.00 | 0.11 | 7.39 | Burned/unburned odds ratio | NA | 3.41 ± 1.92 | 1.13 to 10.31 |
| Intercept | 6 | 5.96 | 0.04 | 19.71 | Probability | NA | 0.31 ± 0.12 | 0.13 to 0.57 |

**Table S7.** Model comparison results and parameter estimates from weighted linear mixed-effects models of the ln-transformed mean duration of territorial fights. We fit models using maximum likelihood for model comparison and refit them using restricted maximum likelihood to obtain parameter estimates. Estimates ± standard error and 95% confidence intervals are presented on the response scale. K: number of parameters; ΔAICc: difference in AICc from the top model; $w_i$: Akaike weight; evidence: ratio of the Akaike weight of the best-supported model to that of the focal model.

| Fixed effects | K | ΔAICc | $w_i$ | Evidence | Parameter | Wing ornaments | Estimate ± SE | 95% CI |
|---|---|---|---|---|---|---|---|---|
| Wing ornaments x habitat type interaction | 10 | 0.00 | 0.59 | 1.00 | Burned/unburned ratio | No | 1.02 ± 0.22 | 0.66 to 1.57 |
| | | | | | | Yes | 0.70 ± 0.10 | 0.53 to 0.92 |
| Habitat type | 8 | 1.04 | 0.35 | 1.69 | Burned/unburned ratio | NA | 0.71 ± 0.11 | 0.52 to 0.96 |
| Intercept | 7 | 4.56 | 0.06 | 9.77 | Geometric mean | NA | 2.48 ± 0.83 | 0.72 to 8.55 |

**Table S8.** Model comparison results and parameter estimates from linear mixed-effects models of the mean daily microhabitat temperature (°C). We fit models using maximum likelihood for model comparison and refit them using restricted maximum likelihood to obtain parameter estimates. K: number of parameters; ΔAICc: difference in AICc from the top model; $w_i$: Akaike weight; evidence: ratio of the Akaike weight of the best-supported model to that of the focal model.

| Fixed effects | K | ΔAICc | $w_i$ | Evidence | Parameter | Estimate ± SE | 95% CI |
| --- | --- | --- | --- | --- | --- | --- | --- |
| Habitat type | 4 | 0.00 | 1.00 | 1.00 | Burned–unburned difference | 8.48 ± 2.17 | 4.05 to 12.92 |
| Intercept | 3 | 11.17 | 0.00 | 265.85 | Mean | 39.97 ± 2.82 | 27.74 to 52.19 |

**Table S9.** Model comparison results and parameter estimates from linear mixed-effects models of maximum body temperature (°C). We fit models using maximum likelihood for model comparison and refit them using restricted maximum likelihood to obtain parameter estimates. K: number of parameters; ΔAICc: difference in AICc from the top model; $w_i$: Akaike weight; evidence: ratio of the Akaike weight of the best-supported model to that of the focal model.

| Fixed effects | K | ΔAICc | $w_i$ | Evidence | Parameter | Wing ornaments | Estimate ± SE | 95% CI |
| --- | --- | --- | --- | --- | --- | --- | --- | --- |
| Wing ornaments x habitat type interaction | 10 | 0.00 | 0.65 | 1.00 | Burned–unburned difference | No | 9.04 ± 2.92 | 2.91 to 15.18 |
| | | | | | | Yes | 1.58 ± 2.02 | -3.52 to 6.68 |
| Habitat type | 8 | 2.58 | 0.18 | 3.63 | Burned–unburned difference | NA | 2.86 ± 1.92 | -1.41 to 7.12 |
| Intercept | 7 | 2.63 | 0.17 | 3.73 | Mean | NA | 32.83 ± 1.38 | 26.82 to 38.83 |

**Table S10.** Model comparison results and parameter estimates from generalized linear mixed-effects models of the probability of perching during territorial defense. Parameter estimates ± standard error and 95% confidence intervals are presented on the response scale. K: number of parameters; ΔAICc: difference in AICc from the top model; $w_i$: Akaike weight; evidence: ratio of the Akaike weight of the best-supported model to that of the focal model.

| Fixed effects | K | ΔAICc | $w_i$ | Evidence | Parameter | Wing ornaments | Estimate ± SE | 95% CI |
|---|---|---|---|---|---|---|---|---|
| Wing ornaments x habitat type interaction | 9 | 0.00 | 0.81 | 1.00 | Burned/unburned odds ratio | No | 0.84 ± 0.49 | 0.27 to 2.63 |
| | | | | | | Yes | 1.93 ± 0.87 | 0.79 to 4.67 |
| Intercept | 6 | 4.18 | 0.10 | 8.09 | Probability | NA | 0.05 ± 0.04 | 0.01 to 0.21 |
| Habitat type | 7 | 4.44 | 0.09 | 9.21 | Burned/unburned odds ratio | NA | 1.94 ± 0.95 | 0.74 to 5.07 |

**Table S11.** Model comparison results and parameter estimates from beta regression models of the proportion of each pond covered by vegetation. We back-transformed estimates from the logit scale and multiplied by 100 to present parameter estimates ± standard error and 95% confidence intervals as percentages. K: number of parameters; ΔAICc: difference in AICc from the top model; $w_i$: Akaike weight; evidence: ratio of the Akaike weight of the best-supported model to that of the focal model.

| Predictor | K | ΔAICc | $w_i$ | Evidence | Parameter | Estimate ± SE | 95% CI |
|---|---|---|---|---|---|---|---|
| Habitat type | 3 | 0.00 | 0.72 | 1.00 | Burned–unburned difference | 36.42 ± 12.42 | 12.09 to 60.76 |
| Intercept | 2 | 1.86 | 0.28 | 2.53 | Mean | 41.24 ± 7.93 | 25.70 to 56.77 |

**Table S12.** Model comparison results and parameter estimates ± standard error and 95% confidence intervals from linear models of body condition for three dragonfly species. For each species, we quantified the body condition of adult males as residuals from ordinary least-squares regressions of ln-transformed body mass (mg) on body length (mm). K: number of parameters; ΔAICc: difference in AICc from the top model; $w_i$: Akaike weight; evidence: ratio of the Akaike weight of the best-supported model to that of the focal model.

| Species | Predictor | K | ΔAICc | $w_i$ | Evidence | Parameter | Estimate ± SE | 95% CI |
|---|---|---|---|---|---|---|---|---|
| *L. proxima* | Intercept | 2 | 0.00 | 0.58 | 1.00 | Mean | 0.00 ± 0.02 | -0.03 to 0.03 |
| | Habitat type | 3 | 0.61 | 0.42 | 1.35 | Burned–unburned difference | -0.05 ± 0.04 | -0.13 to 0.02 |
| *L. quadrimaculata* | Intercept | 2 | 0.00 | 0.53 | 1.00 | Mean | 0.00 ± 0.03 | -0.05 to 0.05 |
| | Habitat type | 3 | 0.25 | 0.47 | 1.13 | Burned–unburned difference | 0.10 ± 0.07 | -0.05 to 0.25 |
| *S. internum* | Intercept | 2 | 0.00 | 0.74 | 1.00 | Mean | 0.00 ± 0.01 | -0.02 to 0.02 |
| | Habitat type | 3 | 2.11 | 0.26 | 2.87 | Burned–unburned difference | 0.00 ± 0.03 | -0.05 to 0.05 |

### SUPPLEMENTARY FIGURES

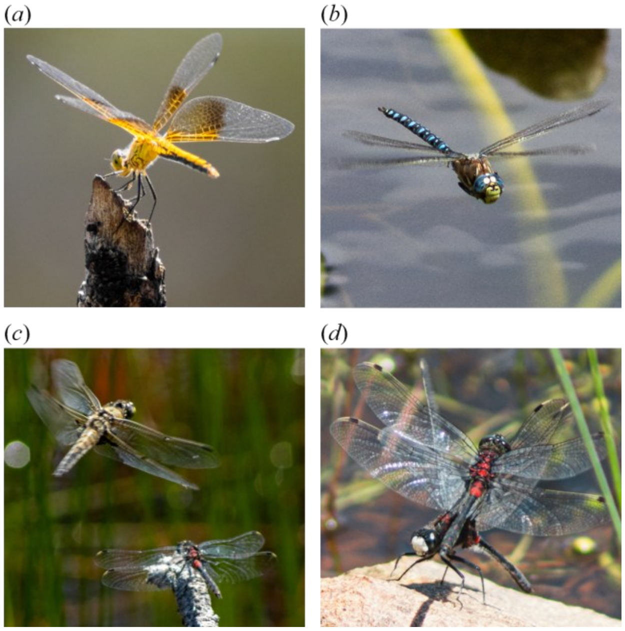


**Figure S1.** Ethogram of dragonfly behaviors during territorial defense: (a) perching (*Sympetrum semicinctum*), (b) patrol flight (*Aeshna interrupta*), (c) an interspecific fight (*Libellula quadrimaculata* and *Leucorrhinia proxima*), and (d) an intraspecific fight (*Leucorrhinia proxima*).

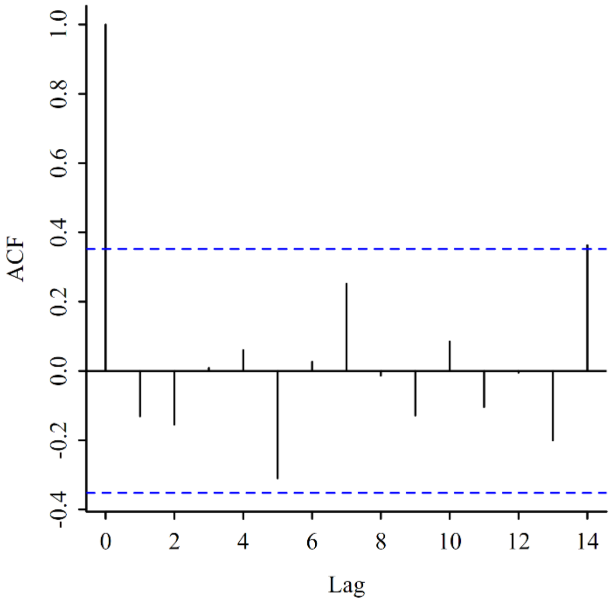


**Figure S2.** Autocorrelation function (ACF) plot of model residuals from the linear mixed-effects model of daily mean microhabitat temperature with habitat type as a fixed effect and wildfire ID as a random intercept. Most residual autocorrelation coefficients (solid vertical lines) fell within the 95% confidence bounds (dashed blue lines) across temporal lags, indicating no substantial temporal autocorrelation.

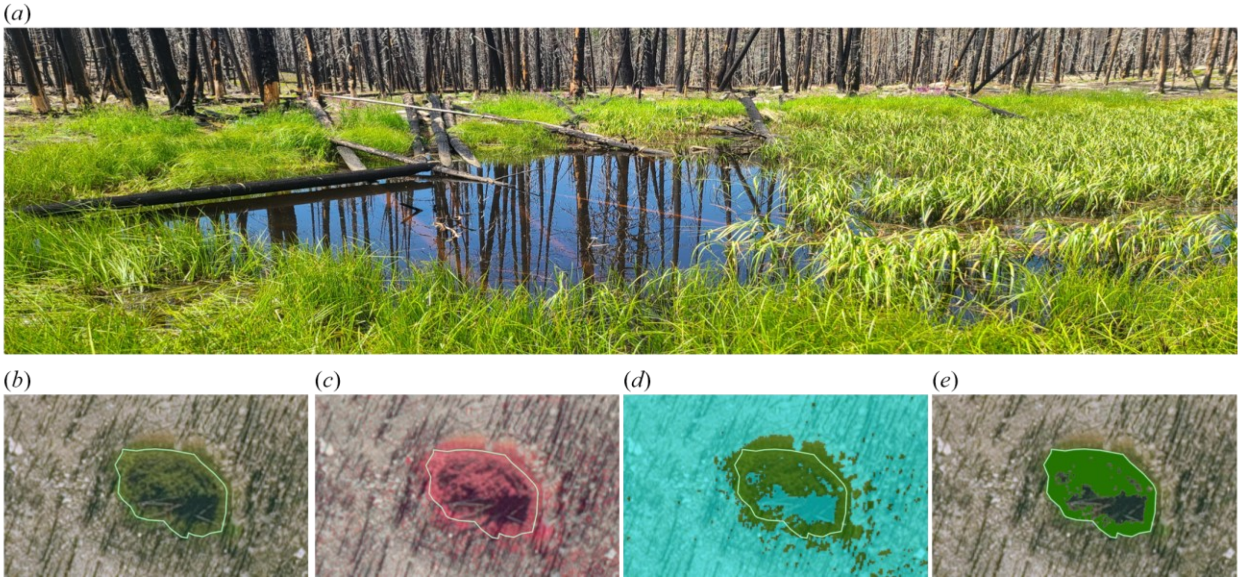


**Figure S3.** Geospatial workflow for measuring aquatic vegetation cover as a proxy for defensible mating habitat: (a) a field photograph of a burned research site, (b) natural color and (c) color infrared NAIP imagery at 30 cm resolution, (d) the NDWI overlay, and (e) the vegetation/water mask used to calculate the proportion of the pond covered by aquatic vegetation. The outline in (b–e) delineates the estimated pond boundary.

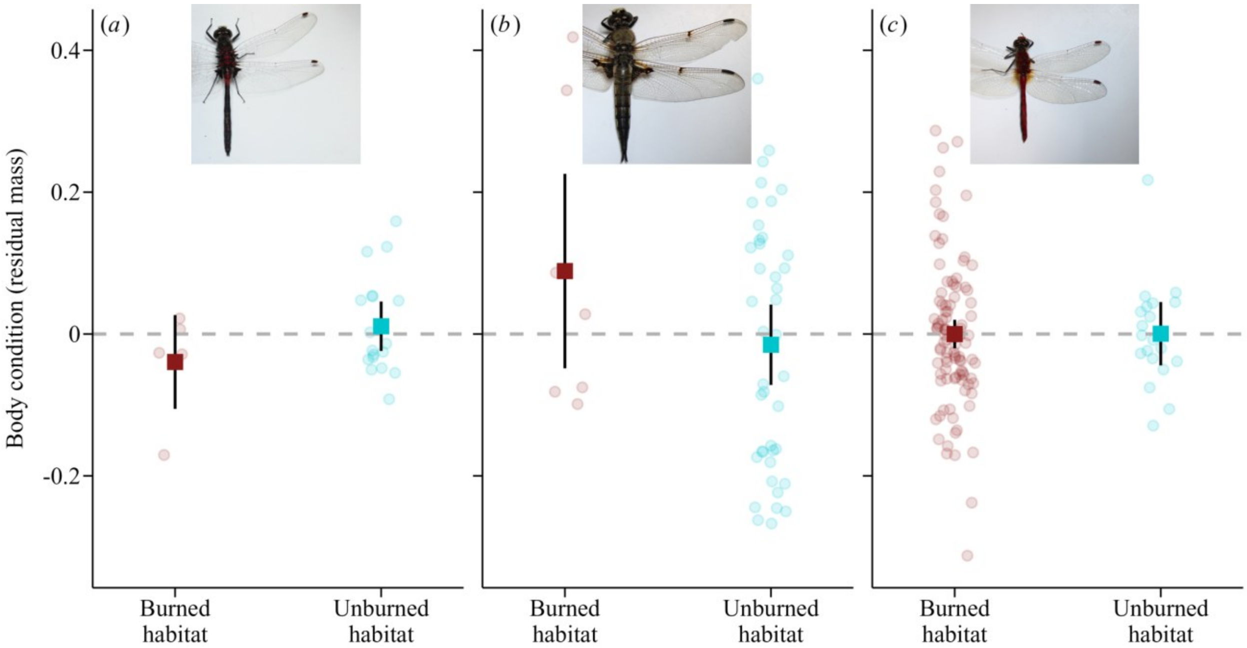


**Figure S4.** Body condition of adult males in burned and unburned habitats for (a) *L. proxima*, (b) *L. quadrimaculata*, and (c) *S. internum*. Positive residuals indicate individuals that were heavier than expected for their body length, and negative residuals indicate individuals that were lighter than expected. Squares and error bars show estimated marginal means and 95% confidence intervals from linear models, and points show individual values. Each panel includes a representative photograph of the focal species used to measure body length.
